# Three-dimensional genome structure of human and monkey brains reveals dark genome topology

**DOI:** 10.64898/2026.12.25.776715

**Authors:** Lynette X. Chan, Bibudha Parasar, Darrin T. Schultz, Satoshi Takenawa, Achuthan Raja Venkatesh, Jenny Shi, Joshua S. Danoff, Andrea Gaspert, Emily Reilly, Meagan Chambers, Yu Chen Liu, John Newman, Jody E. Hooper, Keren Haroush, Kevin Monahan, Alistair N. Boettiger, Heng Li, Longzhi Tan

## Abstract

Specific interchromosomal interactions drive biological processes such as olfaction and immunity, but remain challenging to study for nearly 200 years. Here we developed three methods to overcome this hurdle: We solved the first 3D genome structures of human and monkey brains using diploid chromosome conformation capture with de novo phasing (Dip-Novo), systematically identified patterns across brain and body atlases using correlated interchromosomal interaction groups (intergroups), and profiled previously inaccessible interactions involving repetitive DNA using dark genome topology (Dark-GT). We discovered that centromeres aggregate in human neurons around birth, transiently strengthening this “C compartment.” Six chromosomes progressively sink to the nuclear center and form a heterochromatic core in human, but not monkey or mouse, cerebellar granule cells, fusing B and C compartments. Genetic and chemical perturbations bidirectionally modulate interchromosomal programs. Our work provides an integrated view of interchromosomal interactions, repetitive DNA, and their organizational principles across cell types, ages, and species.

## Introduction

The quest to understand how different chromosomes interact at specific loci and how repetitive DNA is spatially organized dates back nearly two centuries, to the discovery of the human nucleolus in the 1830s, a nuclear structure later found to involve both processes. Since then, locus-specific interchromosomal interactions have been shown to play important roles in olfaction (*1–3*), immunity (*4–6*), genome stability (*5*, *7*), and neurodevelopmental disorders (*8*). Likewise, repetitive DNA, often referred to as the “dark matter” of the genome, has been shown to underlie many pathways such as ribosome biogenesis (*9*), cell division (*10*), stress response (*11*, *12*), chromatin organization (*13*), and vision (*14*, *15*). Despite their biological and clinical significance, the organizing principles of specific interchromosomal interactions and repetitive DNA across ages, cell types, and species remain poorly understood because existing technologies face three fundamental challenges.

First, no methods can solve the three-dimensional (3D) genome structure of human or primate tissues with uniformly high resolution. Although our single-cell sequencing method, Dip-C, solved the genome structure of human blood cells at 20-kb resolution (*16*), it required a special donor whose diploid genome was previously phased by sequencing his parents and/or individual sperm cells (*17*)—a procedure incompatible with routine clinical tissues and outdoor primate colonies. As a result, although we and others have collectively generated hundreds of thousands of chromatin contact maps from the human brain and body (*18–26*), none produced 3D structures. The few imaging-based studies, on the other hand, had limited resolution and genomic coverage, measuring one chromosome at 250-kb resolution in the brain (*21*) or the whole genome at ∼3-Mb resolution in the tonsil (*27*), and did not resolve parents-of-origin. This lack of high-resolution structure has become a major bottleneck in understanding genome organization in human and primate tissues.

Second, genome-wide patterns of interchromosomal interactions have not been systematically analyzed across ages and species with cell-type precision. Unlike intrachromosomal contacts, which have been extensively characterized in 3D genome atlases, interchromosomal contacts were often excluded from data analysis (*18*, *20–24*, *26*, *28–30*). Studies that analyzed interchromosomal contacts in vivo, including our and others’ discoveries of Chr 7–Chr 17 interactions in mouse neurons (*31–35*) and Chr 1–Chr 9–Chr 11–Chr 16 interactions in human cerebellar granule cells (*25*), were limited to either a few cell types or bulk Hi-C of mixed cell types (*36*, *37*), precluding an unbiased and comprehensive view of cell type–specific interchromosomal interactions.

Third, existing methods cannot resolve how repetitive DNA on each chromosome interacts with the rest of the genome in single cells. Most studies, whether sequencing- or imaging-based, excluded repetitive DNA such as centromeric satellites and nucleolar organizer regions (NORs) from data analysis and probe design. Among the few exceptions, long-read sequencing methods such as Pore-C (*38*) and CiFi (*39*) mapped repetitive DNA contacts in bulk cell lines and insects, but are costly and have not been demonstrated in single cells or mammalian tissues; short-read sequencing studies, also conducted on bulk samples, either estimated repetitive DNA contacts by probabilistic modeling such as mHi-C (*40*, *41*) and Hicberg (*42*), or measured one type of repeats (NOR) by specialized biochemical enrichment such as nHi-C (*43*) and 4C (*44*). On the other hand, while broad or chromosome-specific probes such as Tigerfish (*45*) can image repetitive DNA, their multiplexing has been limited to a few loci. As a result, little is known about how the dark matter of the genome is spatially organized across age, cell types, and species.

To overcome these longstanding hurdles, here we report three technologies that jointly reveal previously unknown programs of age-, cell type–, and species-dependent interchromosomal and repetitive DNA organization (**Fig. 1A**). Among these technologies, “diploid chromosome conformation capture with de novo phasing” (Dip-Novo) combines Dip-C with de novo genome assembly and a new method of single-cell–based phasing validation to solve the first 3D genome structure of human and monkey brains. “Correlated interchromosomal interaction groups” (intergroups) unbiasedly identify modes of interchromosomal contacts from hundreds of cell types across brain and body atlases. “Dark genome topology” (Dark-GT) resolves single-cell contacts between repetitive DNA and the rest of the genome, precisely distinguishing primate centromeric/pericentromeric satellites from different chromosomes, without the need for long-read sequencing.

**Fig. 1.**
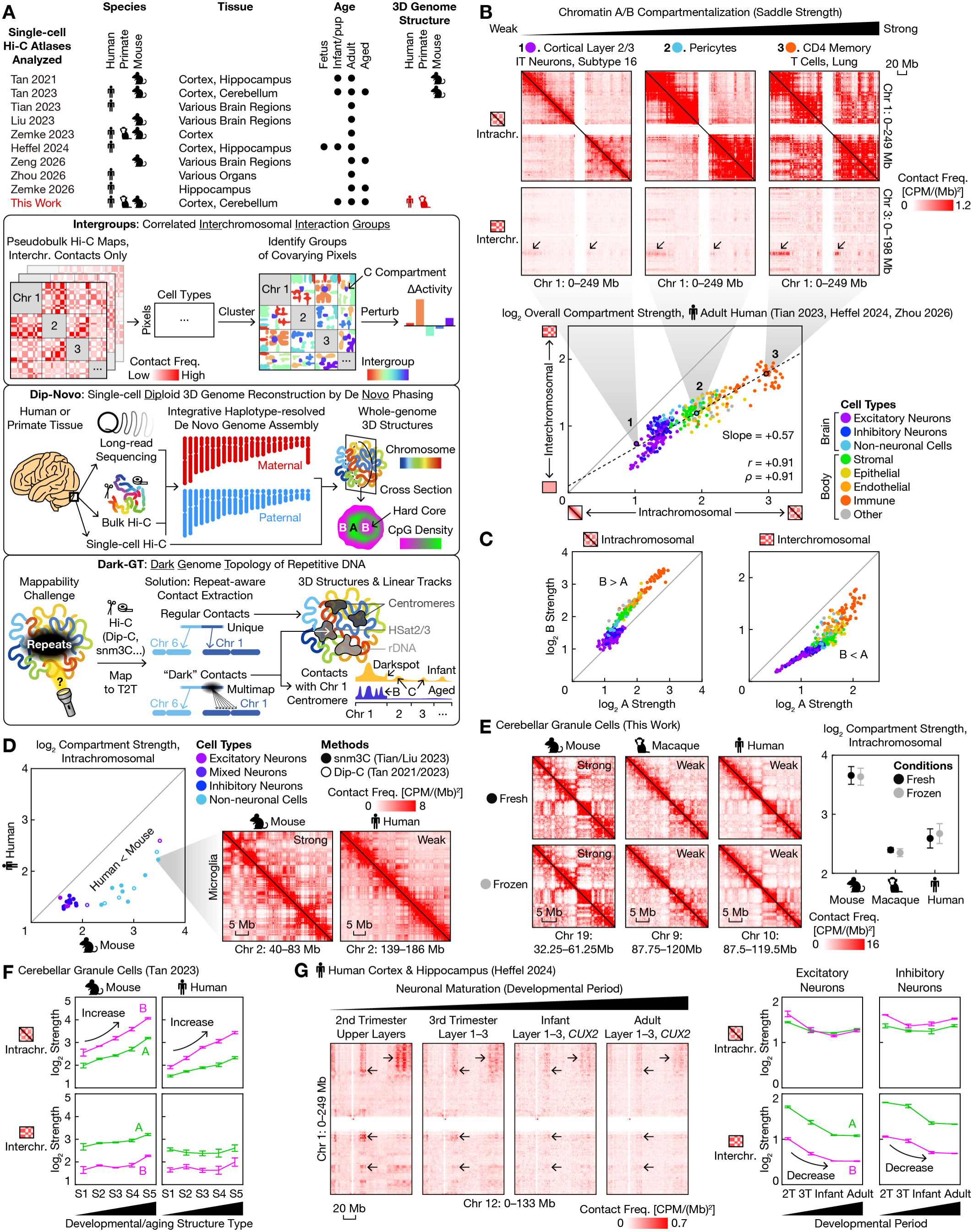
Study overview and global patterns of intra- and interchromosomal contacts across age, cell type, and species. (A) Study overview. T2T: telomere-to-telomere. HSat: human satellite. rDNA: ribosomal DNA. (B) Top: Representative intra- and interchromosomal contact maps (1-Mb resolution) across cell types. Bottom: Comparison of inter- and intrachromosomal compartment strengths across adult human cell types. *r* = 0.91 (*P* = 2 × 10^−136^) and *ρ* = 0.91 (*P* = 1 × 10^−135^), *n* = 351 pseudobulks. Neurons exhibit lower compartment strength than other cell types (Mann–Whitney U test *P* = 1 × 10^−51^). CPM: contacts per million. (C) The B compartment is stronger than A in intrachromosomal contacts (left; Wilcoxon signed-rank test *P* = 1 × 10^−55^), while the A compartment is stronger than B in interchromosomal contacts (right; *P* = 3 × 10^−59^). (D) Left: Comparison of intrachromosomal compartment strengths between mice and humans. *n* = 29 matched cell types across atlases. Humans have weaker compartments than mice (Wilcoxon signed-rank *P* = 2 × 10^−7^ and 3 × 10^−2^ for snm3C and Dip-C, respectively). Right: Representative contact maps (250-kb resolution) of homologous regions. (E) Left: Representative contact maps (250-kb resolution) of homologous regions in mouse, monkey, and human cerebellar granule cells, processed either fresh (top) or frozen (bottom). Right: Intrachromosomal compartment strengths (mean ± SEM; *n* = 2 and 3 donors for mice and humans, respectively, and *n* = 2 technical replicates for the monkey). Fresh and frozen tissues have similar strengths (paired *t*-test *P* = 0.85). (F) Developmental/aging changes in intra- (top) and interchromosomal (bottom) A/B strengths (mean ± SEM among donor pseudobulks) in mouse (left) and human (right) cerebellar granule cells. Intrachromosomal A and B strengths increase with developmental/aging states in both species (mouse A: *ρ* = 0.94, *P* = 4 × 10^−10^; mouse B: *ρ* = 0.94, *P* = 1 × 10^−9^; human A: *ρ* = 0.84, *P* = 7 × 10^−8^; human B: *ρ* = 0.93, *P* = 5 × 10^−12^). (G) Left: Representative interchromosomal contact maps (1-Mb resolution) of developing human cortical neurons. Right: Developmental changes in intra- (top) and interchromosomal (bottom) A/B strengths (mean ± SEM among pseudobulks) in human cortical and hippocampal excitatory (left) and inhibitory (right) neurons. Interchromosomal A and B strengths decrease with developmental states (*ρ* = −0.71 to −0.60; *P* = 3 × 10^-7^ to 2 × 10^-3^), while intrachromosomal strengths decrease less (*ρ* = −0.36 to +0.27; *P* = 0.023 to 0.23). 2T: second trimester. 3T: third trimester.

We show that spatial organization of interchromosomal contacts and repetitive DNA is highly age- and cell type–specific. Notably, this overarching principle manifests in profoundly different ways in different species, ranging from pan-neuronal inward movement (sinking) of large gene clusters in mice, preferential aggregation of the primate-specific alpha satellite (αSat) in perinatal neurons that strengthens the centromeric/pericentromeric “C compartment” (*15*, *46*), to cerebellum-specific chromosome sinking around the ape-specific human satellites 2 and 3 (HSat2/3) that fuses the B and C compartments and forms a central heterochromatic core, which we validated with confocal microscopy. When functionally interrogated, some of these programs can be bidirectionally modulated by genetic and chemical perturbations involving the nuclear envelope, histone modifications, and neurotrophic factors. Our work therefore unlocks previously overlooked and potentially programmable dimensions of genome regulation that might underlie the remarkable functional complexity of the brain and body.

## Results

### Multi-atlas analysis enables a holistic view of genome organization

To systematically characterize patterns of interchromosomal and repetitive DNA organization across ages, cell types, species, and tissue conditions, we combined nine publicly available single-cell Hi-C (scHi-C) atlases (*18–22*, *25*, *29*, *30*, *47*) with newly generated data including the first comparison between fresh and frozen tissues (**Fig. 1A**). The nine atlases encompassed a variety of species (humans, non-human primates, and mice), organs, brain regions, developmental/aging periods, and scHi-C methods (Dip-C and snm3C-seq, hereafter “snm3C”). To address the lack of published scHi-C data on fresh human tissues, which confounds cross-species comparison, we generated parallel fresh and frozen data from four human donors, a monkey, and two mice with Easy Dip-C (*48*). We uniformly removed mapping artifacts using ENCODE blacklists (*49*). Together, these data comprised nearly 0.6 million cells and nearly 200 billion total contacts (120 billion intrachromosomal and 72 billion interchromosomal) across the brain and body.

Across cell types, we found that intra- and interchromosomal contacts showed correlated strengths of overall A/B compartmentalization but distinct relative contributions from the A and B compartments. We quantified the strengths of overall compartmentalization, of the euchromatic A compartment, and of the heterochromatic B compartment with a well-established metric, the saddle strength (*48*, *50*), augmented with a semi-automated pipeline to correct compartment eigenvector (E1) flipping across hundreds of pseudobulk samples. This measure was robust against sequencing depth. While saddle strengths of intrachromosomal contacts are known to follow a characteristic cell-type ranking where neurons are the weakest (*20*, *21*, *37*, *51*, *52*), little is known about interchromosomal saddle strengths in vivo. We found that interchromosomal saddle strengths generally followed the same cell-type ranking as their intrachromosomal counterparts, with a high correlation of ρ = +0.91 and a relationship of *saddle*_interchr._ ∼ *saddle*_intrachr._^+0.57^ across adult human cell types (**Fig. 1B**). While we confirmed that the B compartment was generally stronger than A for intrachromosomal contacts (*53*) especially in non-neuronal cells, interchromosomal contacts consistently exhibited stronger A compartment A than B (Wilcoxon signed-rank test, *P* = 9.6 × 10^−56^ and 2.8 × 10^−59^) (**Fig. 1C**), echoing our observation that chromosome intermingling is enriched at the most euchromatic loci in the blood and in vitro (*16*).

We found strengths of overall A/B compartmentalization to differ substantially between species. Although saddle strengths generally followed the same cell-type ranking in matching human and mouse data, their magnitudes were consistently higher in mice than in humans, by ∼130% and ∼50% in intra- and interchromosomal saddle strengths, respectively, among non-neuronal cells and ∼30% and ∼50% among neurons (Wilcoxon signed-rank test, *P* = 2.4 × 10^−7^ and 0.031 for snm3C and Dip-C, respectively). This species difference was observed in all datasets examined, regardless of scHi-C methods (**Fig. 1D**) and tissue preparations (fresh vs. frozen paired t-test, *P* = 0.85). (**Fig. 1E**). Therefore, by performing scHi-C on fresh human tissues for the first time, we both provided experimental support for the widespread use of frozen tissues and demonstrated that weaker chromatin compartments in humans were not a result of freezing and thawing.

Despite general correlation between intra- and interchromosomal compartmentalization (**Fig. 1B**), neurodevelopment presented two notable exceptions where intra- and interchromosomal compartment strengths became decoupled. Cerebellar granule cells, which constitute ∼80% of neurons in the human brain, preferentially strengthened intrachromosomal saddle strengths over the lifespans of both humans and mice (Spearman ρ = 0.84 – 0.94, *P* < 10^−7^) (**Fig. 1F**). Fetal human cortical and hippocampal neurons, by contrast, had preferentially stronger interchromosomal saddle strengths than their adult counterparts (Spearman ρ = −0.71 – −0.60, *P* = 2.8 × 10^−7^ to 0.0018) (**Fig. 1G**).

Our conclusions were robust against the choice of compartment strength metrics. Instead of the contact-based saddle strength, a recent imaging study in mice defines an A/B compartment segregation score based on median 3D distances, producing an opposite cell-type ranking where neurons are the strongest (*54*). Using our Dip-C and Dip-Novo data, which captured both contact maps and 3D structures from the same cells, we bridged the two metrics with broadly defined 3D contacts and showed that our conclusions held regardless of the definition.

### Intergroups unbiasedly identifies cell type– and age-dependent interchromosomal hubs

Beyond coarse-grained measures such as compartment strengths in pseudobulks, we demonstrated that single-cell interchromosomal contact maps alone could delineate major cell types and developmental states. Previously, scHi-C data has been analyzed with either intrachromosomal contacts alone, or all contacts combined such as our algorithm of spatial CpG density–based chromatin A/B compartment values (scA/B) (*16*, *47*, *48*). Here we modified scA/B to use only interchromosomal contacts. In each atlas examined, uniform manifold approximation and projection (UMAP) of interchromosomal scA/B separated many cell types/states, including major neuronal subtypes (cerebellar granule cells, other excitatory neurons, and inhibitory neurons), glial types, vascular cells, many cell types in other organs, and developmental periods. This finding suggests that single-cell interchromosomal contacts encode identity of major cell types and developmental states.

To systematically identify cell type– and age-specific patterns of interchromosomal contacts across atlases, we developed intergroup analysis. We first generated 321 and 434 pseudobulk interchromosomal contact maps from mouse and human cell types (and developmental/aging states where applicable), respectively, at 2.5-Mb resolution (**Fig. 2A**). We treated contact map pixels as data points and clustered them based on contact frequencies across cell types/states, using principal component analysis (PCA) followed by Leiden clustering. After filtering out noisy outliers, we termed these clusters of correlated pixels intergroups.

**Fig. 2.**
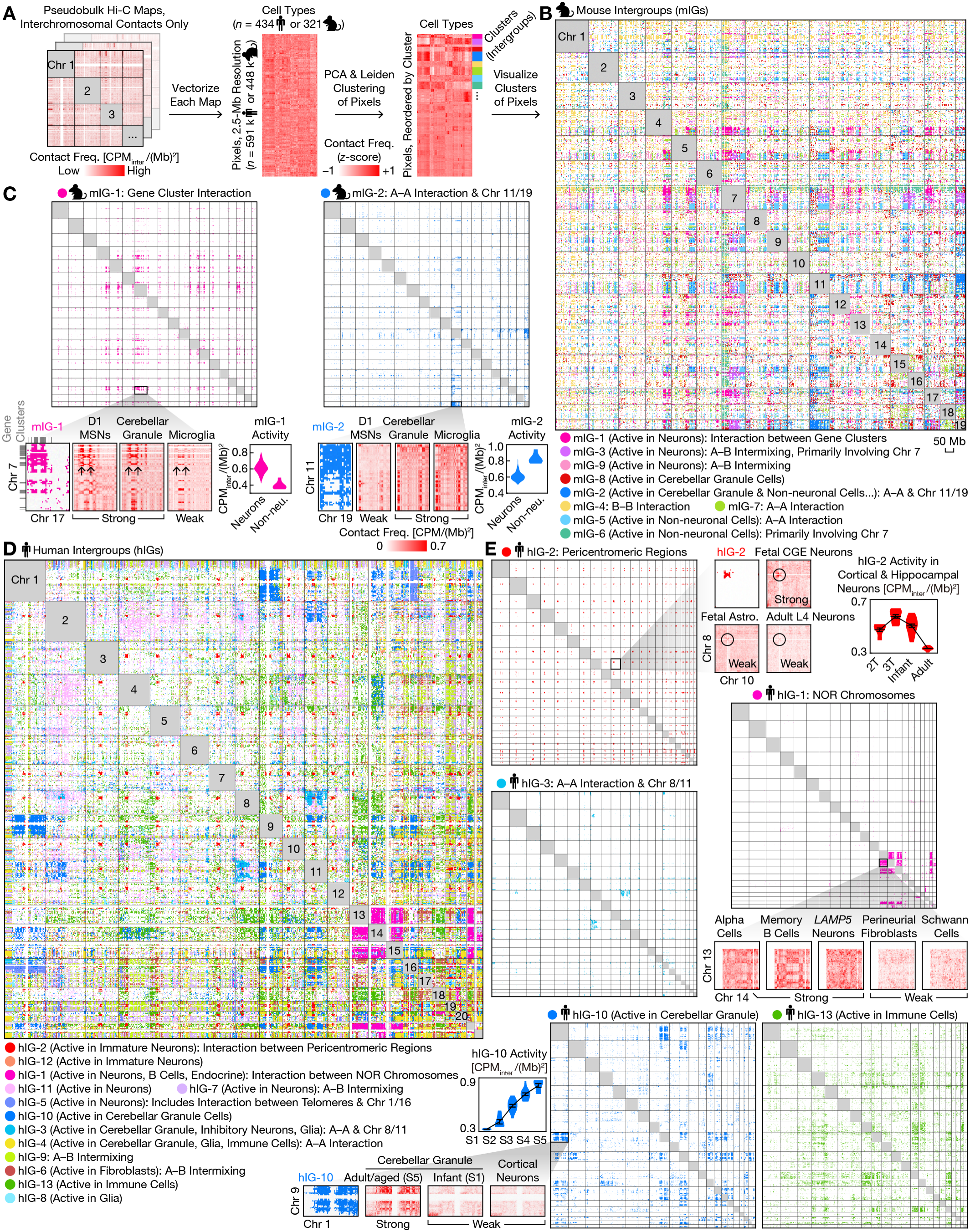
Intergroup analysis unbiasedly identifies cell type– and age-dependent interchromosomal hubs. (A) Schematic of intergroup identification. PCA: principal component analysis. CPM_inter_: contacts per million interchromosomal contacts. (B) Genomic distribution and brief description of each mouse intergroup (mIG). (C) Representative mIGs showing genomic distribution (top), representative interchromosomal contact maps, and quantification of activity across cell types (bottom). mIG-1 is more active in neurons (two-sided Mann Whitney test *P* = 4 × 10^−8^), while mIG-2 is more active in non-neurons (*P* = 5 × 10^−8^). (D) Genomic distribution and brief description of each human intergroup (hIG). (E) Representative hIGs showing genomic distribution, representative interchromosomal contact maps, and quantification of activity across developmental/aging states (mean ± SEM among cell-type pseudobulks). Kruskal-Wallis *P* = 1 × 10^−7^ for hIG-2 time course; *ρ* = 0.93, *P* = 3.1 × 10^−18^ for the increase of hIG-10 across developmental/aging states. CGE: caudal ganglionic eminence.

The nine mouse intergroups (mIGs) faithfully recapitulated known age- and cell type–specific interchromosomal hubs/compartments, and revealed additional patterns not captured by previous studies (**Fig. 2B**). In mouse olfactory sensory neurons (OSNs), we previously discovered specific interactions between gene clusters such as olfactory and vomeronasal receptors (ORs and VRs), coincident with sinking of associated chromosomes (most notably, Chr 7 and 17) during neurogenesis (*1*, *2*, *31*, *32*) and later generalized to postnatal development of cortical, hippocampal, and cerebellar neurons (*25*, *47*). This hub was recapitulated by mIG-1, which was specifically active (as quantified by mean contact frequency) in adult neurons across the brain, validating our approach (**Fig. 2C** left). We further found mIG-1 more active in inhibitory neurons, revealing previously unknown subtype enrichment. Similarly, mIG-2 and −8 jointly recapitulated specific interchromosomal contacts and strong A/B compartmentalization in adult and aged cerebellar granule cells (*25*), but showed a previously overlooked distinction: mIG-2, which captured general A compartmentalization and specific Chr 11–Chr 19 interactions, was active in both cerebellar granule cells and non-neuronal cells, corresponding to granule-specific sinking of Chr 11 and microglia-specific sinking of Chr 19 (**Fig. 2C** right); in contrast, mIG-8, which included focal Chr 14–Chr 15–Chr 16 interactions, was more specific to cerebellar granule cells. Other mIGs primarily corresponded to general A/B compartmentalization.

Notably, the 13 human intergroups (hIGs) captured a broader range of unexpected interchromosomal patterns, many involving regions near repetitive DNA such as HSat2/3, αSat, NOR, and telomeres (**Fig. 2D**). While hIG-3, −5, and −10 jointly recapitulated our recently reported interchromosomal hub in cerebellar granule cells that intensifies over the lifespan (*25*), they distinguished the more granule-specific Chr 1–Chr 9–Chr 11–Chr 16 interactions, often adjacent to large HSat2/3 blocks (hIG-10 and −5), from a separate mode of Chr 8–Chr 11 interactions shared with non-neuronal cells and inhibitory neurons (hIG-3) (**Fig. 2E** bottom left). Surprisingly, unlike most other intergroups, which either remained stable or intensified over time, hIG-2 and −12 jointly represented transient, neuron–specific aggregation of pericentromeric regions that peaked around birth, a critical window of brain plasticity (**Fig. 2E** top). This genomic pattern provides experimental support for the centromeric/pericentromeric C compartment in computational models (*15*, *46*), reminiscent of condensin II deletion in a leukemia cell line (*55*), and raises the possibility that centromeres, best known for functions in cell division, might play a role in brain maturation. Furthermore, hIG-1 captured aggregation of NOR-bearing chromosomes specifically in adult neurons and a few non-neuronal types (**Fig. 2E** middle right), potentially providing genome-architectural support for neurons’ prominent nucleoli and high demands for ribosome biogenesis and protein synthesis. Finally, among non-neuronal cells, hIG-8, −6, and −13 were specific to glia, fibroblasts, and immune cells, respectively (**Fig. 2E** bottom right).

Within an intergroup, reclustering of pixels further resolved interchromosomal interactions that showed related but distinct cell-type specificity, and in some cases, linked intergroups to cell type–specific genes. Among subclusters of hIG-3, hIG-3a/b were more active in neurons while hIG-3c and −3d were more active in oligodendrocyte progenitor cells (OPCs) and oligodendrocytes/Schwann cells, respectively. Consistent with this cell-type specificity, hIG-3d was centered around an ∼8-Mb region that included oligodendrocyte-enriched genes *QKI* (a known regulator of myelination) and *AGPAT4*. On the other hand, hIG-5 harbored a diversity of subclusters, including the cerebellar granule cell–enriched hIG-5a (Chr 1– Chr 16 interactions), the cortical intratelencephalic (IT) neuron– and claustrum-enriched hIG-5b/c/e/f, and the medium spiny neuron (MSN)–enriched hIG-5d, which captured aggregation of telomeres. Finally, subclustering of hIG-1 revealed that while most NOR-bearing chromosomes aggregated in neurons, Chr 13–Chr 15 (hIG-1c) and Chr 14–Chr 21 (hIG-1e) interactions were particularly active in memory B cells and pancreatic endocrine (α/β/δ) cells, respectively, suggesting that different cell types might utilize different chromosomes for ribosomal biogenesis. Together, interchromosomal scA/B and intergroup analyses provide an unbiased and quantitative view of locus-, age-, cell type–, and species-specific interchromosomal interactions.

### Dip-Novo solves the 3D genome structure of human and monkey brains

How are intergroups organized in 3D? Answering this question requires solving high-resolution genome structure, which has not been achieved for human or other primate tissues. To overcome this challenge, we developed Dip-Novo, which combined Dip-C (*16*) with latest advances in haplotype-resolved de novo genome assembly and variant calling to accurately phase genomes and reconstruct diploid structure from human or other primate donors, without the need for parental genotypes.

In Dip-Novo, we integrated three approaches to phase the genomes of two healthy human donors from our recent atlas (*25*)—an infant (0.2-year-old) and an aged individual (84.2-year-old)—and a young adult (6.5-year-old) rhesus macaque (**Fig. 3A** left). In the first approach, we unbiasedly assembled haplotype-resolved genome sequences from long-read sequencing data and bulk (or pseudobulk) Hi-C data produced with Easy Dip-C (*48*), using our recent hifiasm tool (*56*), and directly called phased heterogeneous SNPs with assembly-to-reference alignment, using our Dipcall tool (*57*). In the second approach, we aligned data to reference genomes, called SNPs from long-read data using our recently preprinted longcallD tool (*58*), and phased these SNPs with bulk/pseudobulk Hi-C data using HapCUT2 (*59*). Despite different computational principles, the two bulk-based approaches produced highly concordant phasing results, with non-flip switch and flip rates both being ∼0.04% among the ∼2.9 million phased SNPs in each human (∼0.02% and ∼6.1 million in the monkey) and a Hamming distance of ∼1%.

**Fig. 3.**
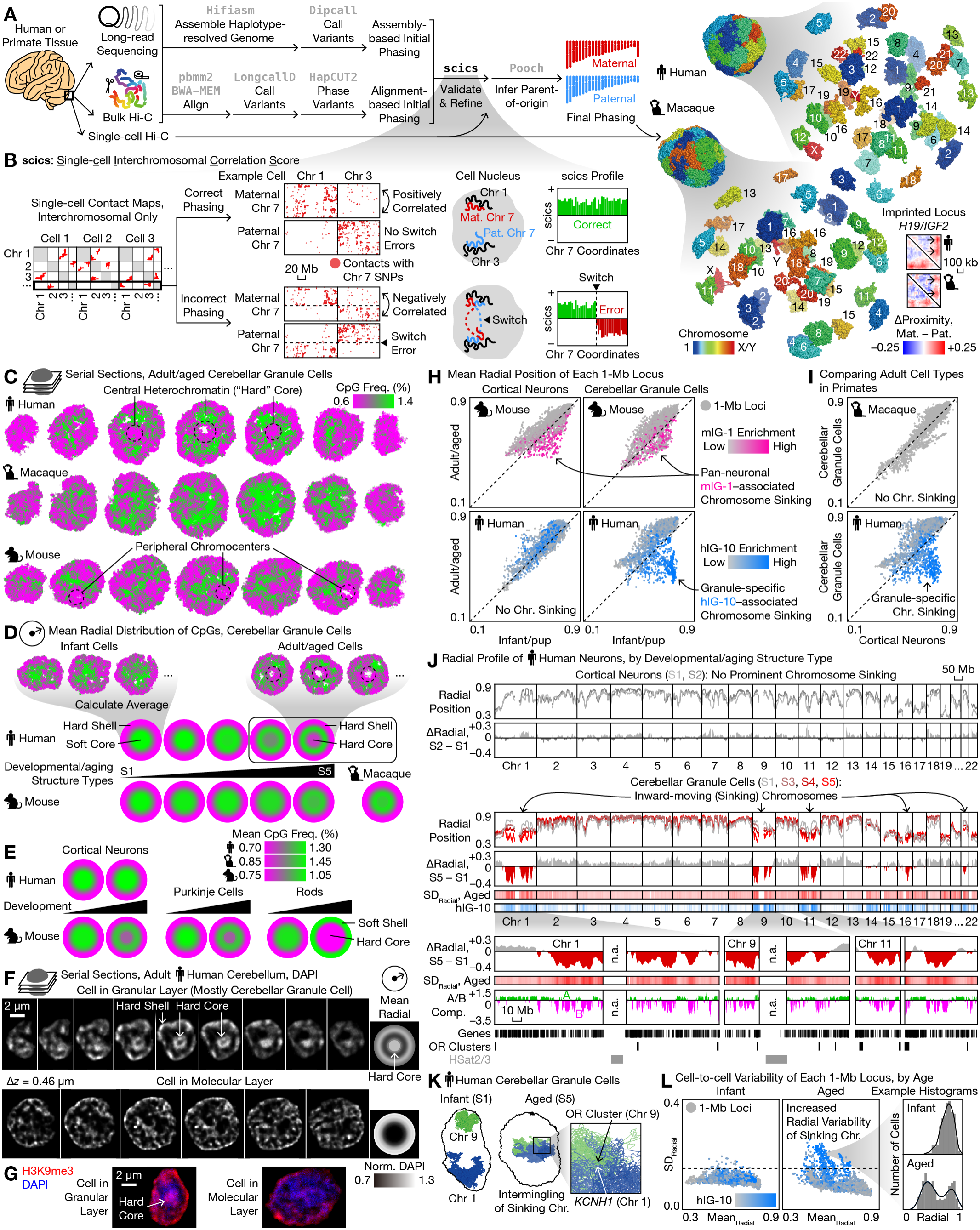
Dip-Novo solves human and monkey 3D genome structures and uncovers chromosome sinking and heterochromatic cores in the human brain. (A) Left: Schematic of Dip-Novo. Right: Representative 3D genome structures (20-kb resolution), and parent-of-origin differences in 3D proximity, defined as fraction of cells where 3D distance is within 3.0 particle radii, of a representative imprinted locus. Mat.: maternal. Pat.: paternal. (B) Schematic of scics. (C) Serial cross-sections of representative human, macaque, and mouse cerebellar granule cells, colored by CpG density. (**D**, **E**) Mean radial distribution of CpG density, quantified by dividing each cell into 50 equal-volume concentric shells, across cell types and developmental/aging states. (F) Left: Representative deconvolved microscopy images of DAPI-stained human cerebellar cells, acquired with a 100× objective and shown as z-stacks. Right: Mean radial distribution of DAPI intensity, normalized by each cell’s mean. (G) Representative immunohistochemistry images of human cerebellar cells stained with anti-H3K9me3 (red) and DAPI (blue), acquired with a 60× objective and shown as maximum-intensity projections. (**H, I**) Comparison of mean radial positions of 1-Mb genomic loci between cell types/states and species, colored by mIG-1 or hIG-10 enrichment. (J) Changes in radial profiles of human cortical neurons (top) and cerebellar granule cells (bottom) across developmental/aging states, shown with tracks of cell-to-cell radial variability, hIG-10 enrichment, A/B compartment eigenvector (intrachromosomal E1 for granule S5; 100-kb resolution), and genes. SD: standard deviation. Comp.: compartment. Reference genome is hg38. HSat2/3 coordinates are estimates. (K) Representative 3D structures of sinking chromosomes, showing interchromosomal interactions between an OR cluster (Chr 9: ∼122.7 Mb) and *KCNH1* (Chr 1: ∼210.8 Mb). (L) Left: Mean and SD of radial position of each 1-Mb locus in infant (left) and aged (right) cerebellar granule cells, colored by hIG-10 enrichment. Right: Representative histograms of radial positions for a sinking locus (Chr 1: 107– 108 Mb).

To finalize phasing results, we developed a third phasing approach based on a new principle derived from scHi-C data, termed “single-cell interchromosomal correlation score” (scics), which provided efficient, orthogonal validation and error correction for bulk-based phasing approaches. We reason that, in each cell, the two homologous chromosomes often occupy distinct territories and therefore have different neighboring chromosomes. As a result, loci on the same haplotype should exhibit highly correlated single-cell interchromosomal contact patterns, whereas loci on different haplotypes should not (**Fig. 3B**), which we validated with scHi-C data from previously phased donors (*16*, *60*). Compared to bulk-based phasing approaches, which only utilized intrachromosomal contacts with SNPs on both legs (∼0.9% of total contacts), scics was 6-fold more efficient because it utilized all interchromosomal contacts with SNPs on either leg (∼5%). As a result, scics could detect large switch errors from as few as one cell. Using hundreds of cells per donor, scics detected three bulk-based phasing errors in each human donor and none in the monkey, producing orthogonally validated, highly accurate genome phasing for downstream 3D modeling.

Finally, we determined parents-of-origin of each chromosome with DNA methylation signals from long-read data, using the recently preprinted Pooch tool (*61*) for humans or its predecessor PatMat (*62*) for the monkey, and reconstructed high-resolution 3D genome structure using Dip-C (**Fig. 3A** right). We obtained a total of 855 structures at 20-kb resolution from the cortex and cerebellum of the three donors. Note that we were unable to reconstruct ∼5% of the monkey’s mappable genome because of runs of homozygosity; this did not affect our conclusions. These haplotype-resolved structures provide a 3D view of whole-genome organization in primate tissues, with fine-scale details such as allele-specific structure of imprinted genes (**Fig. 3A** right).

### Sinking chromosomes form a heterochromatic core in human neurons

To our surprise, comparison of 3D genome structure between the three species revealed a CpG-poor, heterochromatic/B-compartment core at the center of aged, but not infant, human cerebellar granule cells, which we termed “hard core,” that was absent from their mouse or monkey counterparts (**Fig. 3C**). Hard-core nuclei were first discovered in the 1980s by imaging the mouse-specific pericentromeric repeat known as major satellite (majSat), which aggregate at the center of mature cerebellar Purkinje cells (*25*, *63–66*), and were later generalized to mature mouse rod photoreceptors, OSNs, and hippocampal neurons (*2*, *14*, *31*, *67*, *68*). However, it is often thought that hard-core nuclei do not exist in humans (*69–71*).

By quantifying hard-core configuration with radial distribution of CpG density, a proxy for the euchromatic A compartment, we showed that human cerebellar granule cells, but not cortical neurons, progressively formed hard cores over developmental/aging pseudotime. We previously showed that neuronal 3D genome follows a pseudotime trajectory of structure types 1–5 (S1–S5) in cerebellar granule cells, and S1–S2 in cortical neurons, over the lifespan (*25*). While the infant-enriched structure types granule S1/2 and cortical S1 adopted a normal, hard-shell soft-core configuration (high CpG at the center, low CpG at the periphery), a hard-shell hard-core configuration (low CpG at both the center and periphery) emerged and intensified in the adult- and aging-enriched granule S4 and S5, respectively (**Fig. 3D**), but not in other human cell types/states (**Fig. 3E**). Hard cores were largely absent from mouse and monkey cerebellar granule cells, even after accounting for the narrower range of CpG density in the mouse genome (*72*), although we could not rule out presence in older animals. Our radial quantification was validated with known hard-core developmental trajectories such as mouse Purkinje cells and rods (**Fig. 3E**).

We orthogonally validated the presence and cell-type specificity of human hard-core nuclei with confocal microscopy. Because heterochromatin has not been imaged in the human cerebellum except for one DAPI image in a study on a different topic (*73*), we stained two adult/aged cerebella with DAPI, a DNA dye that preferentially binds to AT-rich heterochromatin. Consistent with Dip-Novo structure, cells in the granular layer (predominantly cerebellar granule cells) often harbored prominent DAPI-high cores and exhibited bimodal radial distribution of mean DAPI intensity (high at both the center and periphery), while cells in the molecular layer (a mixture of interneurons and glia) did not (**Fig. 3F**). Using immunohistochemistry, we further demonstrated that human hard cores were marked by the repressive H3K9me3 (**Fig. 3G**), reminiscent of condensin II knockout in a leukemia cell line (*55*).

We identified a hub of six chromosomes that jointly formed the human hard core, underwent cerebellar granule cell–specific chromosome sinking, and drove an age-associated increase in cell-to-cell structural heterogeneity. To understand the chromosomal basis of human hard-core nuclei, we examined genome-wide radial profiles across cell types and developmental/aging states, and correlated radial changes with intergroups. In mice, mIG-1–enriched chromosomes such as Chr 7 and 17 sank in all neurons during postnatal development; in humans, however, chromosome sinking was largely restricted to cerebellar granule cells (**Fig. 3H**). Granule–specific sinking was not observed in the monkey examined, suggesting a potentially ape-specific phenomenon (**Fig. 3I**). Across the human genome, regions that sank were highly enriched in the B compartment, largely corresponded to hIG-10, and were mostly restricted to six chromosomes: Chr 1, 9, 11, 16, 21, and Y (**Fig. 3J**). These chromosomes included all four human chromosomes that harbor very long (>10 Mb) HSat2/3 blocks (Chr 1, 9, 16, Y) (*74*), which might explain the potential ape specificity, as well as Chr 11, which harbors the largest number of human ORs (∼40%), and an NOR-bearing chromosome Chr 21. Intriguingly, their sinking was accompanied by an age-associated increase in cell-to-cell variability of radial positioning, leading to elevated standard deviations (SDs) and bimodal radial distributions among aged, but not infant, cells (**Fig. 3K–L**). Together, our results uncover a striking phenomenon where selective aggregation of a few particularly heterochromatin-rich chromosomes transforms nuclear morphology and generates structural heterogeneity (*75*) over the lifespan in a species- and cell type–specific manner.

### Human pericentromeric regions transiently aggregate during neuronal development

Having established that hIG-10 corresponded to cerebellar granule cell–specific chromosome sinking and hard core formation, we next turned to hIG-2 and −12, which jointly captured interchromosomal pericentromeric interactions (**Fig. 4A**). To quantify pericentromeric contacts, we identified mappable edges around each centromere after ENCODE blacklisting (*49*), and calculated mean contact frequencies within 5 Mb, normalized by total interchromosomal contacts. Our conclusions were robust against the choice of normalization and distance threshold. Across the human brain and body, fetal and infant neurons exhibited the strongest interchromosomal pericentromeric interactions (two-sided Mann-Whitney U test, *P* = 2 × 10^−28^), followed by OPCs, regardless of scHi-C methods (**Fig. 4B**). Cells in other organs generally had weaker pericentromeric interactions than brain cells, with a few exceptions such as pancreatic endocrine cells.

**Fig. 4.**
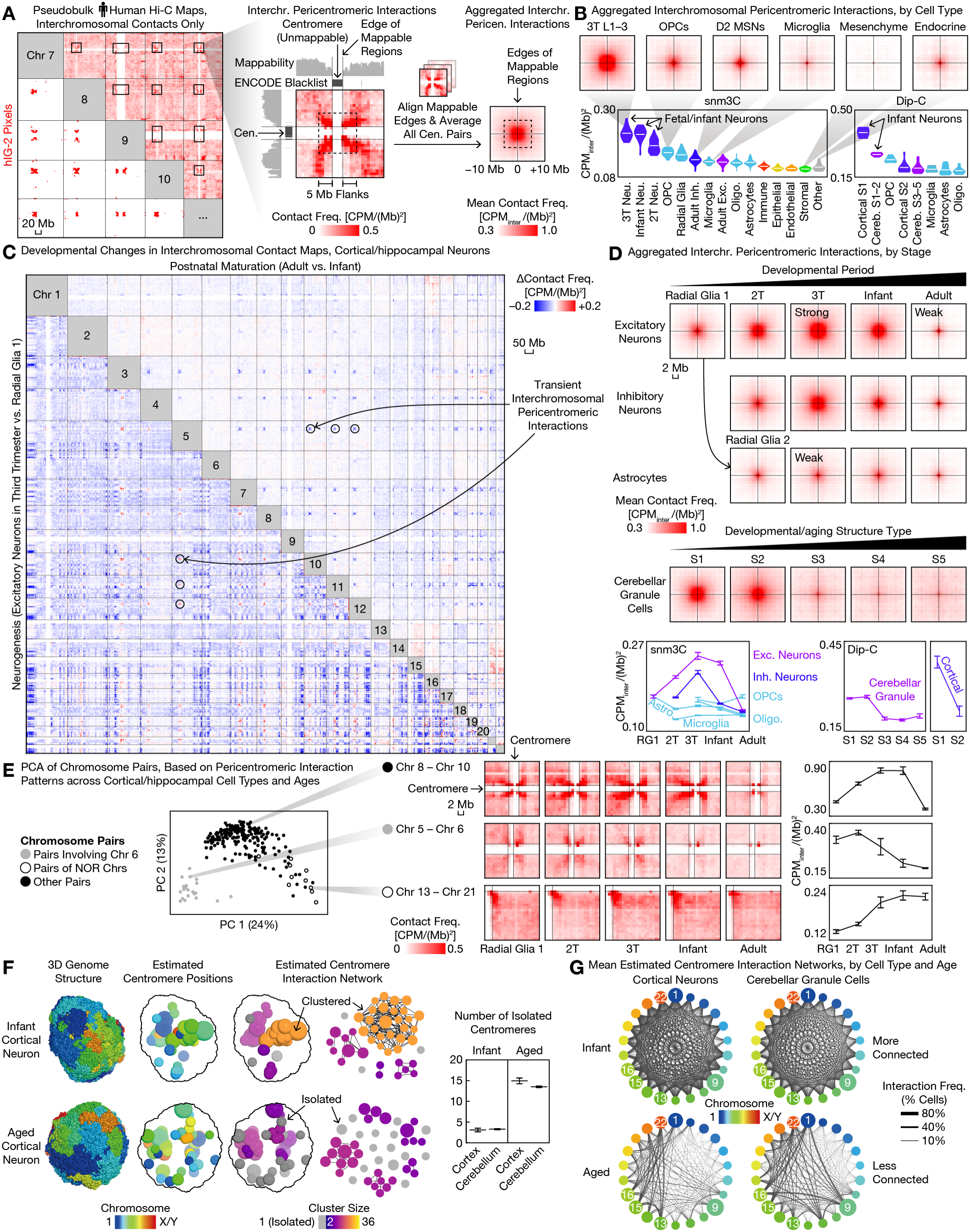
Human pericentromeric regions aggregate transiently in perinatal neurons but stably in OPCs. (A) Schematic of interchromosomal pericentromeric pile-up analysis. (B) Top: Interchromosomal pericentromeric pile-ups (250-kb resolution) in selected cell types/states. Bottom: Violin plots of pile-up strengths among donor/cell-type pseudobulks (*n* = 865 and 81 for snm3C and Dip-C, respectively). In snm3C data, fetal/infant neurons are stronger than adult neurons (two-sided Mann–Whitney U test, BH-adjusted *P* = 9 × 10^−34^) and non-neuronal cells of the brain (*P* = 2 × 10^−28^). Both adult neurons and non-neuronal cells of the brain are stronger than cells in other organs (*P* = 3 × 10^−66^ and 9 × 10^−59^). In Dip-C data, cerebellar granule S1–2 are stronger than S3–5 (*P* = 2 × 10^−5^), while cortical S1 is stronger than S2 (*P* = 1 × 10^−2^). (C) Representative differential contact maps (2.5-Mb resolution) during cortical and hippocampal neuronal development, highlighting transient strengthening of the C compartment. (D) Top: Representative interchromosomal pericentromeric pile-ups (250-kb resolution) across cell types/states. Bottom: Developmental/aging changes in pile-up strengths (mean ± SEM among donor/subtype pseudobulks). (E) Left: PCA of autosomal pairs (*n* = 231) based on z-scored pericentromeric interactions across cell-type/state pseudobulks (*n* = 87). Right: Representative contact maps (1-Mb resolution) and quantification (mean ± SEM) across excitatory neuron development. Lines mark edges of mappable regions. Right: Pericentromeric contact enrichment of each pair across excitatory neuron development. (F) Left: Representative 3D genome structures and estimated centromere positions and interaction networks. Right: Number of isolated centromeres (mean ± SEM) increases with age in both cortical neurons (two-sided Mann–Whitney U test *P* = 9 × 10^−11^, *n* = 22 vs. 42 cells) and cerebellar granule cells (*P* = 2 × 10^−72^, *n* = 220 vs. 218 cells). (G) Mean estimated centromere interaction network by cell type and age.

Examining developmental trajectories in detail, we found that interchromosomal pericentromeric interactions peaked around birth in human neurons but remained stable in OPCs, a pattern that was absent in mice (**Fig. 4C–D**). In the human cortex and hippocampus, pericentromeric interactions peaked during the third trimester (3T) in both excitatory and inhibitory neurons, but declined more rapidly in inhibitory neurons. Cerebellar granule cells also lost pericentromeric interactions over time, but had a lower starting strength at birth than cortical neurons. OPCs, by contrast, remained largely constant and became the strongest cell type in adult humans. We did not observe these patterns in mice. While we lack developmental data and ENCODE blacklist for monkeys, we observed putative OPC-enriched pericentromeric interactions in adult monkeys, regardless of scHi-C methods, suggesting potential conservation among primates. This species dependency is consistent with the primate specificity of αSat sequences.

At the chromosome level, most chromosome pairs shared the same cell-type and temporal pattern of pericentromeric contacts, while a small subset exhibited different time courses. We performed PCA on individual chromosome pairs based on pericentromeric contacts across cortical and hippocampal cell types and developmental states. While most chromosome pairs clustered together in PCA, we observed two additional clusters: pairs that involved Chr 6 peaked at an earlier time, during the second trimester (2T), whereas pairs of short chromosomes, especially those bearing NORs, tended to persist in adulthood (**Fig. 4E**). These chromosomal patterns were consistent with the separation of pericentromeric pixels into hIG-2, −12 (Chr 6–related), and −1 (NOR-bearing), providing a nuanced view of the centromeric/pericentromeric C compartment.

Dip-Novo structures confirmed 3D aggregation of pericentromeric regions in infant human neurons. In each cell, we estimated the 3D position and volume of each centromere/pericentromere by interpolating between the nearest mappable regions and based on DNA lengths (*74*), respectively, and inferred their connectivity network. Our conclusions were robust against volume estimation. In both the cortex and cerebellum, infant neurons showed prominent aggregation of inferred centromeres/pericentromeres, whereas aged neurons had a greater number of isolated (“lonely”) ones (two-sided Mann–Whitney U test, *P* < 10^−10^), which moved toward the nuclear periphery (**Fig. 4F**. Consistent with chromosomal patterns in snm3C data, 3D aggregation of NOR-bearing centromeres/pericentromeres was more resistant to age-associated decline, while Chr 6 was already largely isolated at birth, especially in the cortex (**Fig. 4G**). Additionally, aged cerebellar granule cells showed increased pericentromeric aggregation of Chr 1, 9, and 16, consistent with HSat2/3-associated chromosome sinking and hard core formation.

### Dark-GT reveals age- and cell type–specific organization of repetitive DNA

While intergroups and Dip-Novo uncovered rich spatiotemporal dynamics of mappable regions surrounding repetitive DNA such as αSat, HSat2/3, and NORs, they could not directly measure contacts involving these repeats because most tools discard repetitive/multimapped reads, leaving prominent gaps in contact maps. To address this knowledge gap, we developed Dark-GT to characterize interactions between the dark genome—including active higher-order repeats (aHORs) of αSat that constitute primate centromeres, HSat2/3, majSat, and NORs, together comprising ∼6% of human and mouse genomes (*74*, *76*)—and the rest of the genome, which we termed “dark contacts” (**Fig. 5A**).

**Fig. 5.**
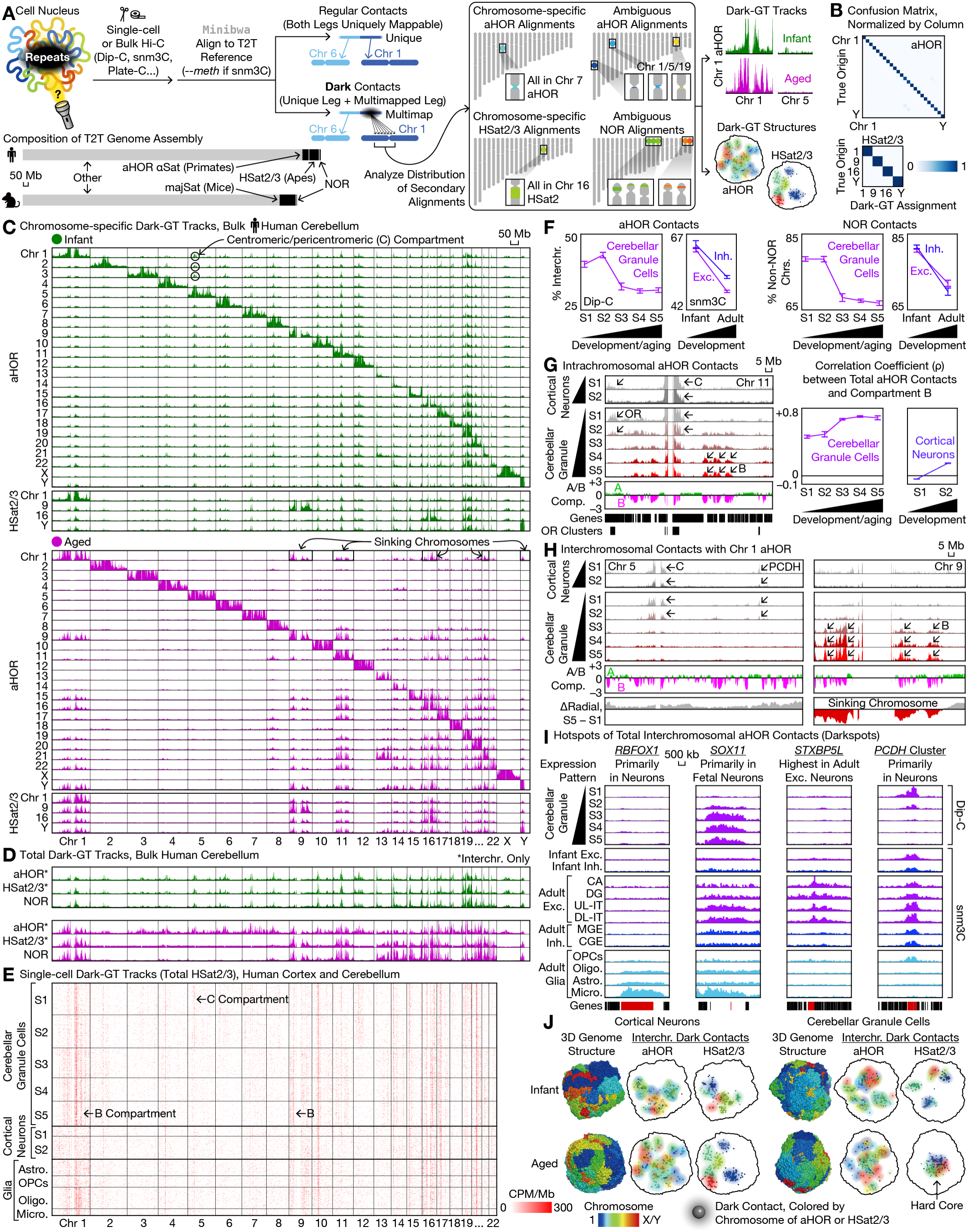
Dark-GT reveals age- and cell type–specific spatial organization of repetitive DNA. (A) Schematic of Dark-GT. aHOR: active higher-order repeat. αSat: alpha satellite. majSat: major satellite. NOR: nucleolar organizer region. Parentheses describe species specificity. (B) Column-normalized confusion matrices showing accuracy of aHOR and HSat2/3 chromosomal assignment for 151-bp simulated reads from human pangenome assemblies, mapped to the T2T-CHM13v2.0 reference genome. (C) Chromosome-specific Dark-GT tracks (1-Mb resolution) of bulk human cerebellar from an infant (top; green) and an aged individual (bottom; magenta). Upper limit of y-axis is 10 times the mean of each row, except Chr 13/14 aHOR (20 times the mean) because of contact sparsity. Reference genome is T2T-CHM13v2.0. (D) Total (or total interchromosomal where applicable) Dark-GT tracks (1-Mb resolution). (E) Representative single-cell Dark-GT heatmap (1-Mb resolution) showing total HSat2/3 contacts in the human cortex and cerebellum (*n* = 5,177 cells). (F) Percentage of intrachromosomal aHOR contacts (left) and percentage of NOR contacts with non-NOR-bearing chromosomes (right) both decrease with age (cerebellar granule cells: aHOR *ρ* = −0.75, *P* = 2 × 10^−5^, NOR *ρ* = −0.57, *P* = 3 × 10^−3^; cortical/hippocampal neurons: aHOR excitatory *P* = 1 × 10^−6^, aHOR inhibitory *P* = 4 × 10^−3^, NOR excitatory *P* = 1 × 10^−6^, NOR inhibitory 4 × 10^−3^). Dip-C and snm3C points are mean ± SEM over donor and subtype pseudobulks with ≥ 5 or ≥ 15 cells, respectively. Exc.: excitatory. Inh.: inhibitory. (G) Left: Representative tracks of intrachromosomal aHOR contacts (100-kb resolution) across developmental/aging states, shown with tracks of A/B compartment eigenvector (intrachromosomal E1 for granule S5; 100-kb resolution) and genes. Right: Correlation (mean ± SEM among donor pseudobulks) between aHOR contacts and the B compartment (1-Mb resolution). C: centromeric/pericentromeric compartment. (H) Representative tracks of chromosome-specific interchromosomal aHOR contacts (100-kb resolution), with an additional track showing changes in radial position. PCDH: protocadherin. (I) Representative Dark-GT tracks (100-kb resolution) showing hotspots of dark contacts (darkspots) around key brain genes (red). (J) Representative 3D structures showing interchromosomal dark contacts. Isolated contacts (< 2 neighbors within 0.2× nuclear radius) are removed.

In Dark-GT, we combined latest advances in sequence alignment and telomere-to-telomere (T2T) genome references to rapidly and accurately detect dark contacts from bulk and scHi-C data. Unlike conventional Hi-C analysis, where both legs of a contact must map uniquely, Dark-GT allowed one leg to be multimapped, building on the concept of multimap-aware analysis in mHi-C (*40*) and, while this manuscript was in preparation, Hicberg (*42*) but with important modifications (**Fig. 5A**). We mapped reads to the latest human or mouse T2T references (*74*, *76*) with our recent minibwa tool (*77*), which offered substantially faster runtimes, optimized control for extracting hundreds of secondary alignments per read, and native, high-accuracy support for bisulfite-based data such as snm3C, compared to BWA-MEM and Bismark in state-of-the-art Dip-C and snm3C analyses. Each multimapped leg was classified based on genomic distribution of secondary alignments to a category such as aHOR, HSat2/3, majSat, and NORs, and additionally to a specific chromosome for aHOR and HSat2/3. Finally, dark contact frequencies were normalized within each category (such as “contacts with Chr 2 aHOR”) to remove confounding factors such interindividual variation in repeat length and chromosomal bias in Dark-GT detection, creating Dark-GT tracks. Our conclusions were robust against the choice of normalization and parameters.

Dark-GT achieved high sensitivity and specificity in capturing dark contacts and determining their chromosomal origins where applicable. We first evaluated Dark-GT by simulating Illumina reads from the human T2T-CHM13v2.0 reference genome with Mason (*78*). Dark-GT captured aHOR, HSat2/3, and NOR reads with high sensitivity (98%, 97%, and >99.99%, respectively) and precision (99.97%, >99.99%, and >99.99%). Most importantly, chromosomal origins were accurately determined for aHOR and HSat2/3 reads with 88% and 97% sensitivity, respectively, and 99.92% and >99.99% precision. Dark-GT was robust against interindividual variation in repetitive DNA sequence. We simulated reads from more than seven thousand recently assembled centromeres/pericentromeres, originating from more than four hundred individuals (hereafter “pangenome”) (*79*). Despite mapping pangenome reads to the T2T-CHM13v2.0 reference, Dark-GT achieved high sensitivity (90% and 94%) and precision (99.8% and 98.2%) in determining chromosomal origins of aHOR and HSat2/3 (**Fig. 5B**).

Applying Dark-GT to public Dip-C and snm3C atlases (*21*, *25*) and newly generated bulk Easy Dip-C data, we found that repetitive DNA was spatially organized in a highly age- and cell type–specific manner in the developing and aging human brain. Dark contacts were preferentially intrachromosomal in all samples examined, confirming Dark-GT’s high accuracy in chromosomal assignment (**Fig. 5C**). We further noted that aHOR contacts became increasingly intrachromosomal with age, and that similarly, NOR contacts became increasingly concentrated to NOR-bearing chromosomes (for example, *P* = 2 × 10^−5^ and 3 × 10^−3^, respectively, in cortical/hippocampal neurons) (**Fig. 5F**). In most cell types/states, with the exception of microglia and mature cerebellar granule cells, both intra- and interchromosomal aHOR contacts were highly enriched in pericentromeric regions and tended to show limited correlation with A/B compartments (Fig. 5C–D, G–H). This data provides direct experimental evidence that many human centromeres/pericentromeres collectively form the C compartment, distinct from both A and B compartments, and is enabled by Dark-GT’s ability to distinguish centromeres from different chromosomes. HSat2/3 and NOR contacts generally followed the same trends as aHOR contacts, suggesting that all three repeat types were associated with the C compartment (**Fig. 5D–E**). Strikingly, cerebellar granule cells underwent a lifelong transformation where dark contacts became increasingly correlated with the B compartment (for example, *ρ* = +0.91, *P* = 3 × 10^−50^ at S5) while losing the characteristic pericentromeric enrichment of the C compartment (**Fig. 5C–H**), suggesting that the B and C compartments progressively fused in these cells over the lifespan. Meanwhile, interchromosomal aHOR and HSat2/3 contacts became increasingly enriched in interactions between sinking chromosomes, suggesting that these repeats directly participate in granule-specific chromosome sinking, and that Dark-GT distinguishes intra- and interchromosomal contacts with minimum crosstalk.

Close examination of intra- and interchromosomal Dark-GT tracks revealed many localized hotspots of dark contacts, which we termed “darkspots.” Darkspots were often age- and cell type–/subtype–dependent, sometimes harbored key brain genes, and exhibited complex relationships with gene expression (*80*, *81*). In some cases, darkspots were associated with gene repression, as expected from their heterochromatic nature. Many cell types harbored darkspots at silent gene clusters such as ORs and zinc finger proteins (ZFPs) (**Fig. 5G**), echoing imaging-based studies of centromere–OR interactions in the mouse nose (*2*). Microglia harbored darkspots at neuronal genes such as *RBFOX1, MACROD2*, and *CSMD1* (**Fig. 5I**). During postnatal development, many neuron types gained a darkspot at *SOX11*, a developmentally downregulated transcription factor. On the other hand, we also observed darkspots that positively correlated with expression. *STXBP5L*, a synaptic protein linked to neurodegeneration, gained a darkspot specifically in many adult excitatory neurons, where its expression is the highest (**Fig. 5I**). Clustered protocadherins (PCDHs), a family of surface adhesion molecules stochastically expressed in neurons, harbored a neuron-specific darkspot (**Fig. 5H–I**), generalizing our previous findings in the mouse nose (*31*, *82*) to the human brain. Interestingly, we noted two exceptions to the PCDH darkspot’s neuron specificity: cerebellar granule cells, which lost this darkspot during development, and OPCs, which harbored this darkspot despite being glial. Our data therefore raises the possibility that stochastic PCDH expression might be relevant to OPCs as well.

Combining Dark-GT and Dip-Novo, we visualized dark contacts in 3D. Using an algorithm inspired by Dip-C (*16*), we accurately imputed the haplotypes of the uniquely mappable legs, with 93% precision (97% and 91% for aHOR and HSat2/3 contacts, respectively) and 41% coverage. This allowed us to directly visualize both the intensified C compartment in infant neurons, and the HSat2/3-associated hard cores in aged cerebellar granule cells (**Fig. 5J**).

### Genetic and chemical perturbations modulate interchromosomal programs

Finally, integrating intergroups and Dark-GT with publicly available datasets demonstrated that certain programs of interchromosomal and repetitive DNA organization could be bidirectionally modulated by functional interrogation. We reanalyzed three studies that spanned genetic perturbation in vivo, such as *Setdb1* knockout (KO) in the mouse brain (*28*, *33*), and chemical perturbations in vitro, including small molecule– and growth factor–based differentiation of stem cells (*83*) and HDAC inhibition in induced neurons (*48*) (**Fig. 6A**).

**Fig. 6.**
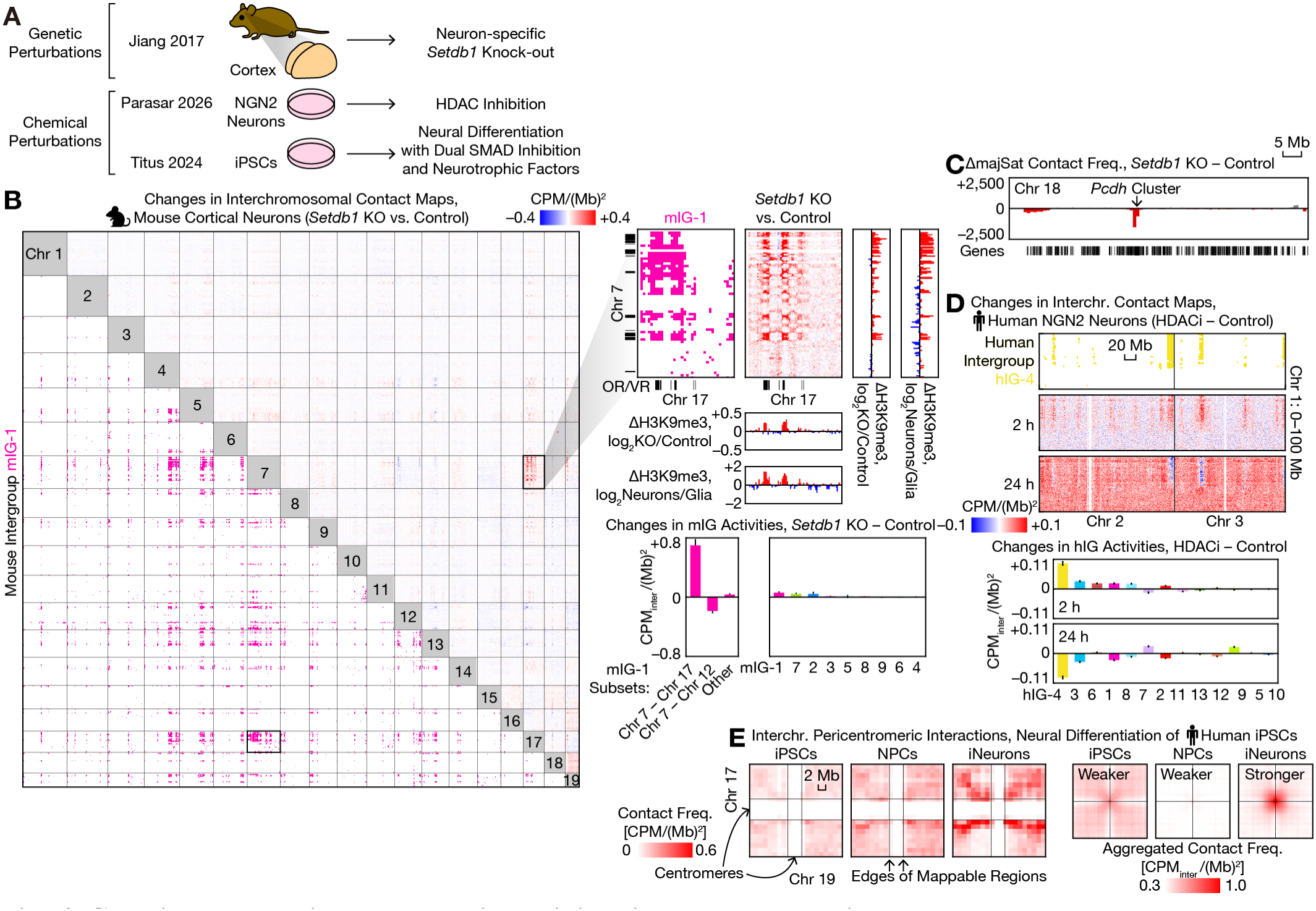
Genetic and chemical perturbations bidirectionally modulate interchromosomal programs and dark contacts. (A) Schematic of datasets and perturbations. NGN2 neurons: NGN2-induced neurons. iPSC: induced pluripotent stem cell. (B) Left: Comparison between *Setdb1* KO–induced differential interchromosomal contact map of cortical neurons (2.5-Mb resolution) and genomic distribution of mIG-1. Top right: Zoom-in view (1-Mb resolution) with additional tracks showing H3K9me3 ChIP-seq differences between KO and control neurons (*n* = 3 biological replicates each), and between control neurons and glia (*n* = 4 each). Bottom right: Changes in mIG activity (mean ± SE among *n* = 2 replicates each). (C) *Setdb1* KO–induced changes in majSat contact profile, shown with gene tracks. (D) Top: Comparison between HDAC inhibition–induced differential interchromosomal contact maps (1-Mb resolution) and genomic distribution of hIG-5. Bottom: Quantification of changes in hIG activity (mean ± SE among *n* = 6 replicates each). HDACi: HDAC inhibition. (E) Left: Representative interchromosomal pericentromeric contact maps (1-Mb resolution) across neural differentiation of iPSCs (*n* = 2 biological replicates per condition). Right: Interchromosomal pericentromeric pile-ups (250-kb resolution). Across chromosome pairs, iNeurons are stronger than both NPCs (Wilcoxon signed-rank test *P* = 7 × 10^−39^) and iPSCs (*P* = 9 × 10^−4^). NPC: neural progenitor cells. iNeuron: iPSC-derived cortical neurons.

*Setdb1* KO in cortical excitatory neurons specifically enhanced a subset of mIG-1 contacts, consistent with epigenetic changes, and disrupted the PCDH darkspot, providing an additional mechanism for its transcriptional dysregulation. We reanalyzed bulk Hi-C data of NeuN-purified cortical neurons (primarily excitatory neurons) that lacked the H3K9 methyltransferase *Setdb1* specifically in excitatory neurons, using a *Camk2a*-Cre driver line (*28*, *33*). Unexpectedly, changes in interchromosomal contacts occurred predominantly between Chr 7 and 17, greatly strengthening mIG-1–associated, mature neuron–specific interactions between OR/VR clusters (**Fig. 6B**), opposite to previous observations that lamin B receptor (*Lbr*) overexpression disrupts OR aggregation in OSNs, which would weaken mIG-1 globally (*2*). Consistently, we observed an increase in the mature neuron–specific H3K9me3 ChIP-seq signal at OR/VR clusters (**Fig. 6B** right), suggesting that cell type–specific H3K9 methylation of gene clusters might contribute to neuronal identity at both epigenetic and structural levels, generalizing previous studies in the nose (*84–87*). Note that the paradoxical increase in H3K9me3 might reflect the fact that ChIP-seq only measures relative distributions. At the PCDH cluster—the primary target of *Setdb1* KO–induced H3K9me3 reduction and transcriptional downregulation (*28*)—Dark-GT revealed specific disruption of the neuron-specific darkspot, accompanied by reorganization of interchromosomal interactions (**Fig. 6B–C**). This finding suggests that direct interactions with centromeric/pericentromeric repeats might promote stochastic PCDH expression, similar to OR regulation.

Human cell culture demonstrated that some interchromosomal programs could be recapitulated in vitro and modulated by exogenous factors. We first reanalyzed Plate-C data of NGN2-induced neurons treated with an HDAC inhibitor (100 nM trichostatin A) (*48*). Consistent with the opposite effects of 2- and 24-h treatments on the intrachromosomal A compartment, we found changes in interchromosomal contacts highly specific to strengthening and weakening of hIG-4, which captured A–A interactions, at 2 and 24 h, respectively (**Fig. 6D**). Interestingly, 24-h inhibition preferentially weakened the B and the A compartments in intra- and interchromosomal contacts, respectively, suggesting that prolonged HDAC inhibition might preferentially disrupt the dominant compartment of each subset (**Fig. 1C**). We next reanalyzed bulk Hi-C data of induced pluripotent stem cell (iPSC) differentiation into neural progenitor cells (NPCs) via dual SMAD inhibition, and subsequently into cortical neurons (iNeurons) via neurotrophic factors (*83*). In iNeurons, we observed a pronounced increase in interchromosomal pericentromeric interactions compared to NPCs or iPSCs (Wilcoxon signed-rank test, *P* = 7 × 10^−39^ and 9 × 10^−4^) (**Fig. 6E**), suggesting that in vitro differentiation can partially recapitulate centromere aggregation in fetal brain development, but not its disaggregation after birth (**Fig. 4D**). While this manuscript was in preparation, a preprint reported increased pericentromeric interactions in iPSC-derived motor neuron differentiation and maturation (*88*), confirming our finding in another neuron type. Together, our reanalyses show that perturbation of chromatin-related pathways can induce time-, locus-, and cell type–dependent changes in interchromosomal and repetitive DNA architecture.

## Discussion

Interchromosomal and repetitive DNA contacts have been largely overlooked in 3D genome studies. Here we continue a long scientific journey that began with the observation of the nucleoli in 1781, followed by centromeres and Rabl configuration in the 1880s, chromocenters in 1908, and chromosome intermingling and OR regulation in 2006. Using intergroups to dissect interchromosomal hubs across cell types, Dip-Novo to extend 3D genome reconstruction to human and monkey cells, and Dark-GT to map repetitive DNA contacts, we show that both interchromosomal and dark contacts are organized in ways that vary across age, cell type, and species. Three patterns especially stand out, reflecting global heterochromatin organization: (1) gene clusters associate with each other and with chromocenters in mouse neurons, (2) chromosomes containing large heterochromatin blocks sink and form a hard core in human cerebellar granule cells, and (3) centromeres aggregate most strongly in human neurons around birth, while forming numerous darkspots around key genes across cell types.

Why do human cerebellar granule cells, the most abundant (50–100 billion per person) neuron type of the brain, form hard cores? Previously, centromeric/pericentromeric repeats from different chromosomes have been shown to coalesce into chromocenters in some species, such as plants, flies, and mice (*89*), but not in humans (*69*). We speculate that the unexpected heterochromatin aggregation in human cerebellar granule cells may be facilitated by several features of these cells, including elevated A/B compartmentalization and ultra-long–range contacts (exceeding those of most glial types), compact cell and nuclear sizes, low transcriptional and neural activities, and low *LBR* expression compared to other neurons in the human, but not mouse, brain. Interestingly, HSat2/3 has known roles in nuclear architecture and gene regulation such as forming nuclear stress bodies (nSBs) upon heat shock and recruiting transcription factors (*90–94*), while nucleolus-associated heterochromatin is known to change during senescence especially around pericentromeric regions (*95*). It remains unclear if the human hard core is related to stress response or senescence, and if granule cells express unusual levels of HSat2/3 RNA and ribosomal RNA.

Recapitulation of fetal brain–like centromere aggregation in human stem cell–derived neurons presents an opportunity to interrogate their mechanisms and functions in vitro. Progressive strengthening of centromere aggregation during maturation of iPSC-derived motor neurons suggests that it is not a mere consequence of transient Rabl configuration after mitotic exit. We speculate that the unusually strong C compartment may be facilitated by fetal epigenetic states. This hypothesis may be tested by comparing iPSC-derived neurons to direct fibroblast-to-neuron conversion, which preserves aspects of age-associated epigenetic states and potentially provides a tractable system for interrogating how aging affects centromere aggregation.

Applying our technologies to a broader range of species, cell types, and disease states may provide valuable insights into the role of 3D genome organization and disorganization in evolution. Many of the repeats characterized here have relatively recent evolutionary origin: αSat is specific to primates, majSat is specific to house mice, whereas HSat2/3 arose in apes (*96–98*). Satellites are known to evolve rapidly through processes such as unequal exchange and meiotic drive (*99*), while still being packaged by conserved architectural proteins (*100*). Furthermore, interchromosomal contacts and repetitive DNA are known to influence karyotype evolution. Loci in frequent contact rearrange more often in cancer, in yeast, and between mammalian lineages (*101–103*). Human NOR-bearing chromosomes undergo Robertsonian fusion (*104*). Evolutionary breakpoints tend to fall at domain boundaries in gibbons (*105*) and in coleoid cephalopods (*106*). Broadly applying Dip-Novo and Dark-GT across the tree of life may elucidate how natural selection shapes repetitive DNA sequence and structure.

This study has limitations. First, intergroup analysis assigns each pixel to one intergroup; future work may allow overlapping intergroups to more accurately reflect complexity of biological interactions. Additionally, we cannot conclude whether the broader diversity of hIGs than mIGs reflects biological differences or a lack of mouse body atlases. Second, Dip-Novo was applied to a small number of individuals; future work will include more donors to study interindividual variation. Finally, although our perturbation analyses demonstrate that interchromosomal hubs can be altered, their functional consequences remain unknown. Targeted deletion of satellite arrays or perturbation of DNA–lamin interactions across cell types will help determine their role in gene expression and cellular function.

## Acknowledgements

We thank Chenghang Zong (Baylor) for advice on Dark-GT, Xiaoke Chen and Wei Qi for cryostat, Jennifer Raymond for guidance on macaque brain dissection, Ritchie Chen (UCSF) and Tom Clandinin for advice on microscopy, Joe Ecker (Salk) and Jingtian Zhou for advice on snm3C-seq data, Nick Altemose and Ting Wang (WashU) for advice on centromeres, Alex Pollen (UCSF), Hunter Fraser, and Maya Kasowski for advice on primate evolution, Chenghua Gu (Harvard) for advice on non-neuronal cells, Laramie Duncan and Stefano Marenco (NIH) for help with human tissues, and Stavros Lomvardas (Columbia), Bin Zhang (MIT), and Liqun Luo for helpful discussion. We thank donors and their families, medical examiners offices, UMBTB, and SMRI brain bank for contribution to NIMH HBCC and to RACS.

## Funding

L.T. was supported by NIH (R35GM162529), Pershing Square, Rita Allen, McKnight, and Simons. H.L. was supported by NIH (R01HG011139 and R01HG010040). K.M. was supported by NIH (R35GM146901) and a Rita Allen Foundation Scholar Award. J.S.D. was supported by NIH (K12GM093854). K.H. was supported by NIH (R01MH112846-05, DP2MH126142-01, 3DP2MH12614201S1), Simons Foundation Bridge to Independence Award, Brain & Behavior Research Foundation Young Investigator Award, Whitehall Foundation Award, and Alfred P. Sloan Research Fellowship. J.E.H. and E.R. were supported by Ludwig Foundation. L.X.C. was supported by NIH (T32GM136568) and NSF (DGE-2146755). B.P. and S.T. were supported by Barres. A.R.V. was supported by Stanford SGF. A.N.B. was supported by NIH (R01GM157292).

## Author contributions

L.X.C., B.P., D.T.S., and L.T. conceptualized the study. L.X.C., B.P., D.T.S., S.T., and J.S. performed the experiments. A.N.B. provided guidance on microscopy. H.L. provided guidance on algorithms. L.X.C. and D.T.S. developed the algorithms. L.X.C., B.P., D.T.S., A.R.V., and J.S. analyzed the data. J.S.D. and K.M. shared unpublished data. E.R., M.C., Y.C.L., J.N., and J.E.H. provided human tissues. A.G. and K.H. provided monkey tissues. L.X.C. and L.T. wrote the manuscript with input from all authors.

## Competing interests

B.P. and L.T. are inventors on a patent application (US 63/824,109) filed by Stanford University that covers Plate-C, and are co-founders and board members of a startup company based on Plate-C. L.T. is an inventor on a patent (US 11,530,436 B2) filed by Harvard University that covers Dip-C.

## Data and code availability

Raw and processed data are in the process of being uploaded to SRA, Zenodo, and GEO; public links will be posted. Code is available on GitHub at https://github.com/lynxxc/interchr-toolkit.

